# SATIVA-epang: Rapid & Accurate Phylogeny-aware Taxonomic Annotation of Molecular Sequences via EPA-ng

**DOI:** 10.64898/2026.12.08.772175

**Authors:** Auguste Gardette, Daniel Lundin, Jean-Daniel Zucker, Alexandros Stamatakis, Eugeni Belda

## Abstract

**Motivation:** Sequences in reference databases are typically labelled by their authors, yet some of these labels are incorrect. Detecting such mislabels requires comparing each sequence with the phylogeny of the remaining sequences. The original SATIVA tool implements this by building a phylogeny of all sequences once, then removing one sequence at a time from it and placing it back via RAxML-EPA to compare its placement with its label. As each of the *n* sequences is placed onto the 2*n* − 5 branches of the pruned phylogeny comprising the *n* − 1 remaining sequences, the cost is quadratic in *n*, making large databases expensive to analyse.

**Results:** To alleviate this, we introduce SATIVA-epang, which replaces RAxML-EPA with EPA-ng, places the sequences back in subsets with one EPA-ng call per subset, and can distribute independent groups of subsets over several machines. Regarding time-to-completion, SATIVA-epang is 11 times faster on 7 051 archaeal 16S rRNA sequences from GTDB, and uses 16 times less accumulated CPU time. We also introduce MislabelBench, a mislabelled sequence identification benchmark comprising 180 datasets built from 2 023 archaeal sequences of GTDB with known artificial mislabels. SATIVA-epang detects 28% more of these mislabels than SATIVA (47 against 37 per dataset at 5%).

**Availability and implementation:** SATIVA-epang is available on bioconda (`sativa-epang`) and at https://github.com/Aaramis/sativa-epang. The benchmark (data, containers, Nextflow workflow) is available at https://github.com/Aaramis/MislabelBench and archived at https://doi.org/10.5281/zenodo.23378298.

**Supplementary information:** Supplementary data are available online.

## Introduction

SATIVA (Kozlov et al., 2016) can detect taxonomically mislabelled sequences in a multiple sequence alignment (MSA) via phylogenetic placement. It removes one sequence at a time from a taxonomy-based tree and places it back via RAxML-EPA (Berger et al., 2011) onto the tree to compare its placement with its label. This procedure, whose cost is quadratic in the number of sequences, renders large databases expensive to analyse. Here, we present SATIVA-epang, which combines the detection capabilities of SATIVA with the speed of EPA-ng (Barbera et al., 2019), a massively parallel reimplementation of RAxML-EPA.

## Implementation

SATIVA-epang replaces RAxML-EPA with EPA-ng, which reads the same inputs and writes placements in the same format, but their placements can differ (Section 3).

SATIVA prunes and places the sequences back onto the tree one after another. SATIVA-epang instead splits them into *S* subsets of similar size, and, for each subset, simultaneously prunes its sequences from the tree and places them back with a single EPA-ng call, which is itself parallel over sequences and branches. *S* is a user parameter (25 by default) with little effect on the errors found (Supplementary Section S1). Sequences are assigned to subsets in the order of their names.

A run has four steps. First, it infers the reference tree from the alignment, constrained by the taxonomy, which alone gives neither branch lengths nor the relationships within taxa. It then prepares the subsets, places their sequences with EPA-ng, and scores each placement against the label to flag putative mislabels. Independent groups of subsets, called batches, can be parallelized over several machines for the placement (Supplementary Section S2.3).

## Evaluation

No reference database is guaranteed to be clean, and to our knowledge, no benchmark exists yet to assess taxonomic correction accuracy. We therefore propose MislabelBench (Fig. 1A). To assemble MislabelBench, we mislabelled a real database comprising 2 023 archaeal 16S rRNA sequences from GTDB r226 (Parks et al., 2022) (Supplementary Table S6), aligned by Infernal (Nawrocki and Eddy, 2013) on the Rfam model RF01959 (Ontiveros-Palacios et al., 2025). These mislabels are hence known, unlike any other mislabels the database may contain. In a given dataset, all mislabels differ from the true labels at the same one of six taxonomic ranks, from species to phylum, and each mislabel is shared by the same number of sequences, 1, 2, 3, 5, or 10. Sharing a mislabel makes it harder to detect, because a removed sequence is then placed next to the others. We mislabelled 1% or 5% of the sequences, drawing them and their mislabels uniformly at random with three seeds. The six ranks, two mislabel proportions (1% and 5%), five numbers of sequences per mislabel (1, 2, 3, 5, 10), and three seeds yield 180 datasets (Supplementary Section S5).

**Figure 1.**
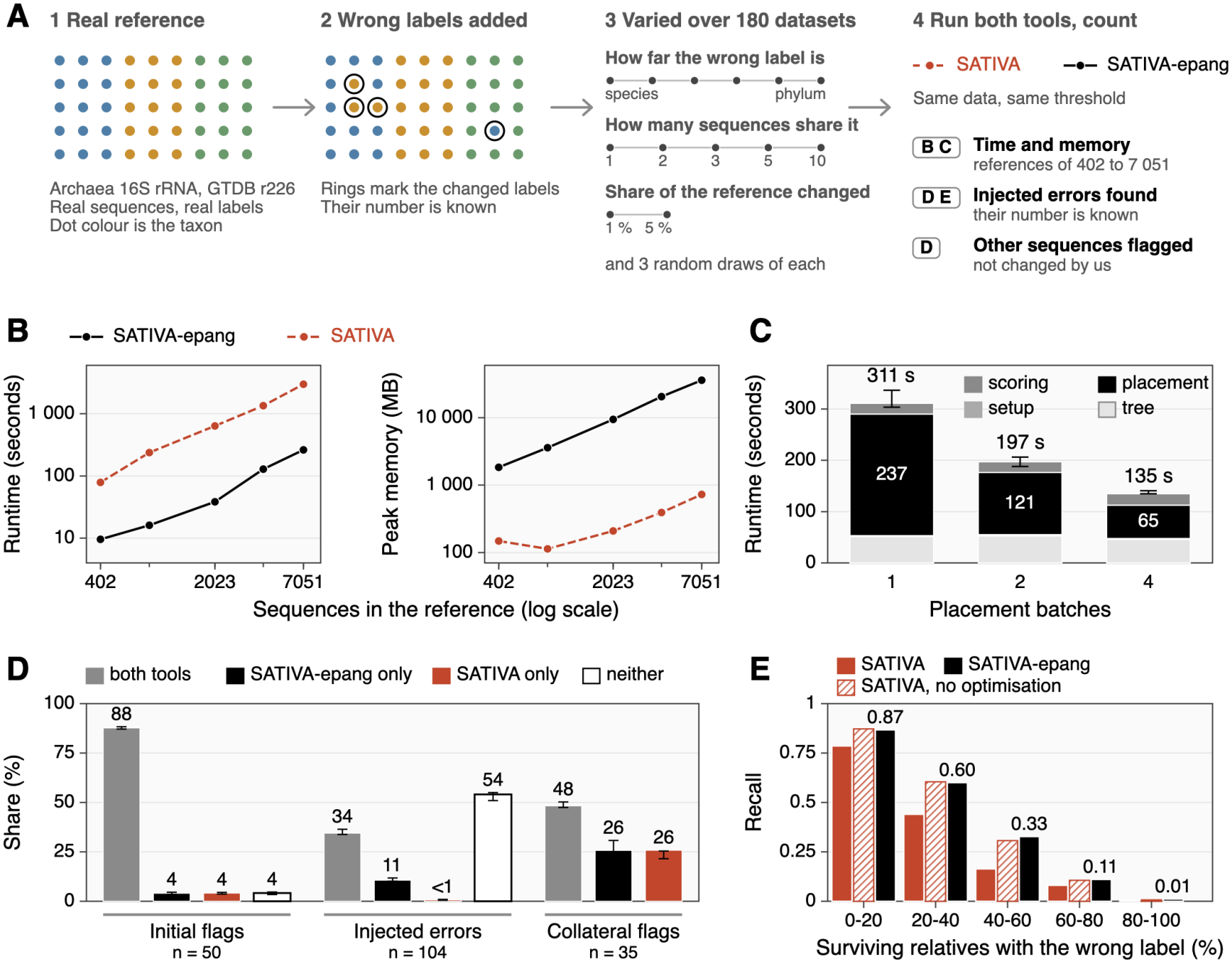
Comparison of SATIVA-epang with SATIVA on the same data. The seed sets the random draw of the sequences being mislabelled and of their new labels. In D, only flags with a confidence of at least 0.511 are counted (Supplementary Section S3.1). **(A) Evaluation protocol.** Sequences of a real database are deliberately mislabelled in known numbers (rings). **(B) Time and memory**. Time to completion and peak memory against the number of sequences in the reference (from 402 to 7 051, logarithmic scale), using eight threads per tool. SATIVA switches to the GTRCAT model beyond 500 sequences, which needs less memory (Supplementary Section S2.2). **(C) Time per step**. Median time of the four steps (tree, subset preparation, placement, scoring) on the full database, over three runs, with the range of the total time to completion as error bar. **(D) Mislabels identified**. Datasets with 5% mislabels. Share of each group flagged by both tools (grey), by SATIVA-epang only (black), by SATIVA only (red), or by neither (empty bar). The groups are the initial flags (SATIVA on the unmodified database), the mislabels, and the collateral flags (unmodified sequences flagged after mislabelling), with their mean number per dataset (*n*). The error bar gives the range over three seeds. **(E) Effect of shared mislabels**. Recall against the share of surviving relatives that already carry the mislabel, for both tools and for SATIVA without branch optimisation (hatched).

SATIVA gives each flag a confidence, the placement weight supporting the proposed taxon. Many flags share the same minimal confidence, 0.510, a fixed value that SATIVA assigns when the declared taxon receives no placement weight. It reflects the code, not the data. We therefore recommend counting only the flags with a confidence of at least 0.511, which we call the threshold. It removes these flags at a small cost in mislabels found (Supplementary Section S3.1).

We run both tools on these datasets. With 5% of sequences being deliberately mislabelled and this threshold, SATIVA finds 37 (35%) and SATIVA-epang 47 (45%), 28% more mislabels (Fig. 1D). Both tools propose the correct label for 95% of identified mislabels (Supplementary Section S6.4). Over the 180 datasets and without a threshold, SATIVA-epang finds more in 119, fewer in 8 and as many in 53.

SATIVA-epang performs better when several sequences carry the same mislabel (Fig. 1E). In the datasets we examined, RAxML-EPA places the mislabels that only SATIVA-epang flags next to another sequence with the same mislabel, whereas EPA-ng places them among their true relatives (Supplementary Section S6.2). The difference comes from the optimisation of the length of the inserted branch, which SATIVA always performs. Skipping it in RAxML-EPA brings its recall to that of EPA-ng (Fig. 1E, Supplementary Section S1, Supplementary Section S1.3).

The database behind MislabelBench is not clean per se, and SATIVA already flags 52 of its sequences at the 0.511 threshold. After the mislabelling, both tools still flag 92% of them, and each flags about 35 further unmodified sequences per dataset, only half of them shared, as a mislabel disturbs the judgement on its neighbours (Supplementary Section S3).

The real database may contain mislabels we do not know of. As a control, we simulated an error-free database with AliSim (Ly-Trong et al., 2022) along a 400-taxon tree from RAxML Grove (Höhler et al., 2022), with a taxonomy derived from the tree (Supplementary Section S7.1). With 5% of mislabels as above, at the three finest ranks and with 1, 2, 3 or 5 sequences per mislabel, SATIVA-epang finds on average 56% of them against 50% for SATIVA, and the gap again concentrates where two or three sequences share a mislabel.

SATIVA-epang is 11 times faster than SATIVA with eight threads (Fig. 1B, Supplementary Section S2). With four batches, the placement is 3.65 times faster (Fig. 1C) and the entire run about 20 times faster than SATIVA (Supplementary Section S2.3). The price to pay is memory, because EPA-ng keeps the likelihood vectors of the whole reference tree in memory and, with eight threads, several placements run at once (Supplementary Section S2.2). For 7 051 sequences, the peak memory reaches about 36 GB with eight threads, against less than 1 GB for SATIVA.

## Availability

SATIVA-epang is available on bioconda (Grüning et al., 2018) (sativa-epang, version 0.10.2) with a pinned container, and at https://github.com/Aaramis/sativa-epang (GPL-3.0). The MislabelBench benchmark (code MIT, data CC BY-SA 4.0) is available at https://github.com/Aaramis/MislabelBench and archived at https://doi.org/10.5281/zenodo.23378298. It is a Nextflow workflow (Di Tommaso et al., 2017) where each tool is pinned by container and each dataset by its sha256 digest. The raw outputs, too large for git, are archived at https://doi.org/10.5281/zenodo.23373680.

## Perspectives

The branch optimisation and the preplacement heuristic can affect how many mislabels are found, so we recommend adapting them to the context. The benchmark can be used as is to assess alternative taxonomic correction methods, including phylogeny-agnostic methods. Scaling up to databases such as GTDB also requires a pipeline, which nf-core/taxmarker (https://github.com/nf-core/taxmarker) prepares in Nextflow.

## Acknowledgements

We are grateful to the Institut Français de Bioinformatique and the IFB Core Cluster platform, financed under the Programme d’Investissements d’Avenir funded by the Agence Nationale de la Recherche (RENABI-IFB ANR-11-INBS-0013 and MUDIS4LS ANR-21-ESRE-0048), for providing computing and storage resources.

