## Supplementary for "SATIVA-epang: Rapid & Accurate Phylogeny-aware Taxonomic Annotation of Molecular Sequences via EPA-ng"

### SATIVA-epang supplementary information

The benchmark repository (https://github.com/Aaramis/MislabelBench) holds the files from which each section is drawn and rebuilds them from the recorded runs (`docs/results.md`). The sections are numbered in the order in which the main text cites them.

- why the two tools differ, Section S1;
- speed and memory, Section S2;
- the collateral flags and the confidence threshold, Section S3;
- the data, Section S4;
- the benchmark, the grid of 180 datasets and the error types, Section S5;
- the mislabels found, Section S6;
- the two controls, simulated and bacterial, Section S7;
- the agreement on the unmodified database, Section S8;
- replaying the benchmark, Section S9.

#### S1 Why the two tools differ

SATIVA-epang differs from SATIVA by the placement engine, by the split into subsets, and by the code that scores the placements. Two controls separate these three factors. The first isolates the engine from the split into subsets, and the second isolates the engine from the scoring code. A third experiment then identifies the setting of the engine responsible for the gap.

##### S1.1 The engine against the split into subsets

For the first control, we ran the protocol of SATIVA (one sequence per subset) with EPA-ng. Table S1 breaks down the difference in recall of the mislabels (the share of them that a tool flags, without a confidence threshold) between SATIVA and SATIVA-epang, for datasets with 5% of mislabels at the family rank and $m$ sequences sharing each mislabel. The engine column is the recall of EPA-ng with one sequence per subset minus that of SATIVA. The splitting column is the recall with twenty-five subsets minus that with one sequence per subset. The splitting effect is zero, except for one seed at $m = 2$ where it is $-0.020$. Using five subsets, which are larger, gives a slightly higher recall at $m = 5$ (0.248 against 0.229 with twenty-five subsets) and at $m = 10$ (0.227 against 0.200), on a single dataset each. The gain in recall therefore comes from the engine and not from the grouping into twenty-five subsets. The rate model does not explain the gain either. Beyond 500 sequences, SATIVA uses GTRCAT whereas SATIVA-epang uses GTRGAMMA (Section S2.2). For the dataset with $m = 2$ (seed 1) of Table S1, SATIVA-epang run on the reference tree built by SATIVA, hence with the same model, branch lengths and tree, reaches a recall of 0.686 against 0.402 for SATIVA, and 0.667 on its own reference. The model therefore changes the recall by 0.019 and the engine by 0.284. The simulated reference of 400 sequences (Section S7.1) lies below the switch, so both tools use GTRGAMMA there, and the gap remains.

Table S1: Recall of the mislabels without a confidence threshold, and decomposition of the gain of SATIVA-epang over SATIVA into the contributions of the engine and of the splitting.

| $m$ | SATIVA | one sequence per subset | 25 subsets | engine | splitting |
|---|---:|---:|---:|---:|---:|
| 1 | 0.921 | 0.960 | 0.960 | **+0.040** | 0.000 |
| 2 (seed 1) | 0.402 | 0.686 | 0.667 | **+0.284** | −0.020 |
| 2 (seed 2) | 0.471 | 0.647 | 0.647 | **+0.177** | 0.000 |
| 3 | 0.343 | 0.490 | 0.490 | **+0.147** | 0.000 |
| 5 | 0.114 | 0.229 | 0.229 | **+0.114** | 0.000 |
| 10 | 0.182 | 0.200 | 0.200 | **+0.018** | 0.000 |

The whole grid leads to the same conclusion. Suppose that the gain came from another sequence sharing the mislabel being removed from the reference together with the sequence tested, because both fall in the same subset. The sequence tested would then be placed as if no other sequence shared its mislabel. This happens with probability $P = 1 - (1 - 1/S)^{m-1}$, where $S$ is the number of subsets, and would raise the recall of SATIVA from its value at $m$ to its value at $m = 1$. The expected gain is $P$ times this difference. This is not what we observe, since this mechanism predicts a gain in recall of $+0.022$ at $m = 2$, where the measured gain is $+0.240$, and of $+0.257$ at $m = 10$, where it is $+0.005$. Moreover, going from twenty-five subsets to five raises $P$ from 0.04 to 0.20 at $m = 2$, yet recall decreases by 0.011.

#### S1.2 A minimal case

For the second control, we compare three versions, all run with one sequence per subset, so that the split into subsets plays no role. They are SATIVA, SATIVA-epang, and SATIVA-epang driving the old engine of SATIVA, RAxML-EPA (`SATIVA_L1O_ENGINE=raxml`), which separates the engine from the scoring code. To locate the divergence, we looked for the smallest case that reproduces it, that is, a sequence that SATIVA-epang flags and SATIVA misses, in a reference small enough to be inspected (Table S2).

Table S2: Verdict of the three versions on the same sequence, according to the size of the reference and to the number of mislabelled sequences it carries.

| mislabelled sequences | sequences | SATIVA | SATIVA-epang | SATIVA-epang + old engine |
|---:|---:|:---:|:---:|:---:|
| 1 | 22 to 2 023 | flags | flags | flags |
| 2 | 183 to 2 023 | misses | misses | misses |
| 10 | 2 023 | misses | misses | misses |
| 20 | 2 023 | misses | misses | misses |
| 40 | 2 023 | misses | **flags** | misses |
| 102 | 2 023 | misses | **flags** | misses |

On an isolated mislabel, the three versions cannot be told apart, since from 22 to 2 023 sequences, with a single mislabelled sequence, they flag it at the same confidence to three decimals. The same test on the 64 sequences that SATIVA-epang found alone gives the same verdict everywhere.

On the six datasets with one sequence per subset, SATIVA-epang alone flags 82 distinct sequences and SATIVA alone 4. On the 82, the version that drives RAxML-EPA misses the sequence like SATIVA in all 78 runs that completed; four runs did not complete. The scoring code is therefore not the cause, and the difference lies in the engine.

The divergence requires many mislabelled sequences. Only one of the 82 cases reproduces it in a reduced reference, the one of 2 023 sequences. With two, ten or twenty mislabelled sequences, SATIVA-epang also misses the sequence. SATIVA-epang flags it from forty mislabelled sequences onwards.

The placement files (`jplace`) show where the two engines diverge. We reran the dataset with the most sequences flagged by SATIVA-epang alone (30) among the six run with one sequence per subset (5% of mislabels at family rank, two sequences sharing each mislabel, seed 1), keeping the placements of both engines. This choice shows the divergence best but does not make the dataset typical. Two other datasets, at $m = 5$ and $m = 10$, are checked at the end of this section. We then read the 102 mislabelled sequences on the tree. For each one, we note the edge of maximal weight, the leaves it dominates, and whether it falls in the clade formed by the other sequence sharing its mislabel and the true relatives. As we expected, 100 sequences out of 102 fall there for SATIVA-epang and 96 for SATIVA, flagged or not. The location of the placement therefore does not separate the flagged from the missed.

Of the 30 sequences that SATIVA-epang flags alone, RAxML-EPA places 29 on the very leaf of the other sequence sharing their mislabel (weight 1.000), which confirms the mislabel. EPA-ng, in contrast, places them among their true relatives (weight 0.997), which contradicts it. The two edges are in the same species clade. Each engine is therefore confident in its own placement, and the two disagree on where the sequence belongs. They do not score the same placement differently. The difference comes from the optimisation of the length of the inserted branch (Section S1.3).

Over the entire dataset, the two readings of the clade agree for 53 sequences out of 102. The same check on two datasets at $m = 5$ (species) and $m = 10$ (family) gives 98 placements out of 105 and 96 out of 110 among the other sequences sharing the mislabel.

#### S1.3 Why the engines differ

We tested the settings with which each engine inserts a sequence into the tree, on five datasets of the grid at the family rank with 5% of mislabels, shared by two to five sequences, always with twenty-five subsets. In the leave-one-out test, RAxML-EPA optimises the lengths of the three branches around the inserted sequence. We rebuilt RAxML-EPA 8.2.3 with a single change that skips this step. Without the switch, the build reproduces SATIVA (recall 0.402 and 170 flags on the first dataset). Without the optimisation, the recall rises on all five datasets, from 0.352 to 0.540 on average, which is that of EPA-ng (0.538, Table S3). The number of flags rises too, by 11 to 26 per dataset. On all 180 datasets of the grid, the recall over 11 178 mislabels without a threshold is 0.484 without the optimisation, against 0.386 for SATIVA and 0.487 for SATIVA-epang, and the curve of RAxML-EPA without the optimisation follows that of SATIVA-epang in every band of Figure 1E of the main text. Switching the optimisation off in EPA-ng, whose default is a faster sliding method, changes the recall by $-0.03$ to $+0.04$. The optimisation of the inserted branch therefore accounts for the gap between the engines.

The preplacement heuristic plays a secondary part. EPA-ng evaluates thoroughly only the branches chosen by a two-phase heuristic, whereas SATIVA applies none below 1 000 sequences and keeps $500/n$ of the branches above. On 15 datasets of the same kind, with one to ten sequences sharing each mislabel, we moved EPA-ng towards the settings of SATIVA. The optimisation of RAxML lowers the recall by 0.093 on average (lower on 13 datasets, higher on 2, exact paired Wilcoxon $p = 0.0009$), a heuristic keeping 24.7% of the branches, the share SATIVA keeps at 2 023 sequences, by 0.052 (12 and 3, $p = 0.003$), and both together by 0.151 (12 lower, 1 higher, 2 ties, $p = 0.0005$). With both, the recall is 0.387 against 0.426 for SATIVA, so the gain of $+0.113$ of SATIVA-epang disappears. The accumulated weight at which RAxML stops keeping placements (0.999) changes nothing alone on the dataset where we tested it.

Table S3: Recall of the mislabels without a confidence threshold, for five datasets at the family rank with 5% of mislabels. $m$ is the number of sequences sharing each mislabel. For each engine, the recall with its own optimisation of the inserted branch and without. RAxML-EPA with its optimisation is SATIVA. EPA-ng is run with a build patched to be able to skip the optimisation, here with the optimisation on, which differs from the released version by 0.02 at most.

| | RAxML-EPA (SATIVA) | | EPA-ng | |
| --- | --- | --- | --- | --- |
| dataset | optimisation | none | optimisation | none |
| $m = 2$, seed 1 | 0.402 | 0.657 | 0.686 | 0.667 |
| $m = 2$, seed 2 | 0.471 | 0.676 | 0.627 | 0.608 |
| $m = 2$, seed 3 | 0.431 | 0.637 | 0.676 | 0.647 |
| $m = 3$, seed 1 | 0.343 | 0.520 | 0.471 | 0.471 |
| $m = 5$, seed 1 | 0.114 | 0.210 | 0.229 | 0.267 |
| mean | 0.352 | 0.540 | 0.538 | 0.532 |

### S2 Speed and memory

All run time measurements are conducted under the same conditions, namely on an AMD EPYC 9754 processor with 128 cores, one run at a time on an exclusively reserved node, and eight threads per tool unless stated otherwise. The cluster mixes four processor generations, with a factor of two per core between the oldest and the most recent, so two measurements taken on different models are not comparable. SATIVA-epang splits the sequences into $S = 25$ subsets, each placed by one call to EPA-ng (about 280 sequences per subset on the full set). The versions are `sativa-epang 0.10.2` and `sativa 0.9.3` (Section S4).

Table S4: Time to completion of both tools on the full set and on the benchmark set. Medians of 4 repetitions per tool on 7 051 sequences and of 7 repetitions on 2 023.

| | 7 051 sequences | | 2 023 sequences | |
| --- | --- | --- | --- | --- |
| | time to completion | ratio | time to completion | ratio |
| SATIVA | 2 983.6 s | | 635.6 s | |
| SATIVA-epang | 262.5 s | 11.4 | 38.5 s | 16.5 |

In CPU time, the ratios are 16.4 and 29.7, respectively.
Use of the 8 threads, 7.98 for SATIVA and 5.54 for SATIVA-epang.

Threads used is the CPU time divided by the time to completion, that is the mean number of busy cores. At 402 sequences, SATIVA-epang uses only 3.09 threads out of 8, rising to 5.54 at 7 051 sequences. The placement is the only step that uses all the threads, whereas the reference tree, the preparation of the subsets and the scoring run on one thread, and these steps take 24% of the run on 2 023 sequences. On a small reference, the placement is short and these steps weigh more. We therefore recommend giving SATIVA-epang fewer threads on a small reference.

#### S2.1 Time to completion and CPU time

Time to completion is the quantity that the user observes. CPU time adds up the work of all the cores and measures the computation independently of parallelism. The two ratios differ because SATIVA occupies 1.99 cores even with a single thread, so its time to completion is about half its CPU time. On 2 023 sequences, one process against one process gives 9.2 in time to completion and 18.4 in CPU time. At eight threads, the ratios are 16.5 and 29.7.

The advantage grows with the size of the reference, then levels off. With one thread each, the CPU-time ratio is 15.3 at 402 sequences, then 18.5 and 18.4 at 801 and 2 023. In time to completion, the ratios are 7.2, 8.9 and 9.2.

Spreading the placement over several batches reduces the time to completion, at the price of a little more computation. On the 7 051 sequences, one, two and four batches need 1 909, 1 930 and 2 080 core-seconds. The time to completion is divided by 3.65 and the computation increases by 9%.

The timings are reproducible. SATIVA-epang varies by 1% between two nodes of the same model. SATIVA varies by 0.7 s on one node and by one third between two nodes. The processor model is recorded with each run.

#### S2.2 Memory

On 2 023 sequences with 1 478 alignment positions, the process with the largest memory peak in SATIVA-epang reaches 1.04 MB per sequence at one thread and 1.30 MB at eight threads. For the whole process tree, the peak is 1.15 MB per sequence at one thread and 4.5 to 5.1 MB at eight threads. At eight threads, four placements run at the same time, each on its own subset and hence on its own reference tree, the one without the sequences of that subset. These trees are topologically distinct, so the conditional likelihood arrays cannot be shared and are held in memory four times.

To quantify the share due to the alignment width, we ran SATIVA-epang on the same sequences at 300, 600, 900, 1 200 and 1 478 alignment positions (evenly spaced along the alignment, taxonomy unchanged). The peak of the largest process grows linearly with the width (Fig. S1). At one thread, it is 974 MB plus 0.389 kB per sequence and per alignment position. At eight threads, 922 MB plus 0.583 kB. The first term does not depend on the width but grows with the number of sequences, at about 0.5 MB per sequence. At 1 478 alignment positions, the width is therefore about half of the peak at one thread and two thirds at eight. Doubling the alignment adds 55% at one thread and 65% at eight, not 100%.

At fixed width, the peak per sequence is flat from 402 to 7 051 sequences (from 1.11 to 1.18 MB at one thread). The other two widths of the benchmark follow the same line. For the largest process at eight threads, the peak is 1.34 MB per sequence for 1 533 alignment positions (bacterial order) and 1.49 MB for 1 778 (simulated reference, 400 taxa).

The memory peak of SATIVA is not monotonic, since it is 99.0 MB at 402 sequences and 52.4 MB at 801, then grows steadily (three repetitions, spread of 0.1 MB). The cause is a setting that SATIVA leaves on `auto`. Beyond 500 sequences, SATIVA switches from GTRGAMMA (four rate categories) to GTRCAT (a single one). The conditional likelihood vectors, which dominate the memory requirements of likelihood-based computations, are then four times smaller. Their size is proportional to the number of rate categories, which predicts a ratio of 1.86 between 402 and 801 sequences. The ratio measured on the RAxML process is 1.89. SATIVA-epang keeps GTRGAMMA at all sizes. Its curve has no break, but beyond 500 sequences, SATIVA-epang performs four times the work per site of SATIVA, which costs it memory and speed.

#### S2.3 Execution in steps

SATIVA-epang runs in four steps, namely inferring the reference tree, preparing the subsets, placing the sequences, and scoring the placements, and it can be stopped and resumed between them. The placement is the most costly step (Fig. 1C of the main text), and we therefore parallelize it over independent batches. Each batch launches several EPA-ng placements in parallel (at eight threads, four placements of two threads each). Fig. S2 gives the speedup for one, two and four batches.

SATIVA was measured four times on the same 7 051 sequences at eight threads, from 2 950 s to 3 368 s (median 2 984 s). SATIVA-epang takes about 263 s at one batch, which is 11 to 13

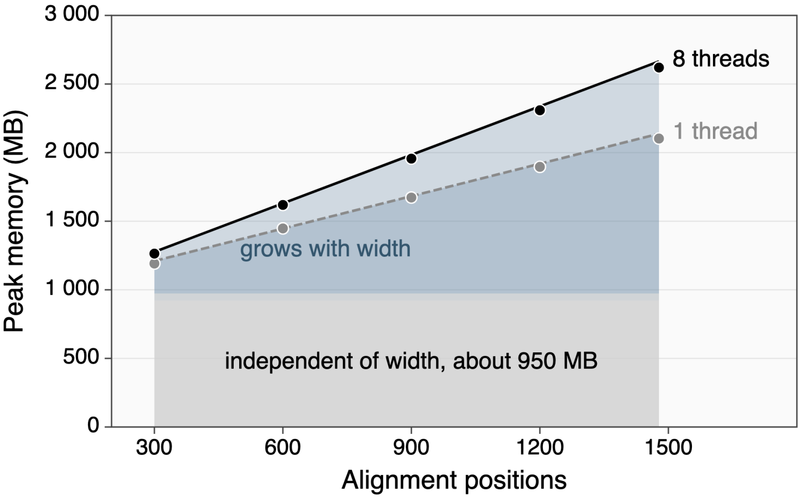


Figure S1: Memory peak of the process with the largest memory peak in SATIVA-epang, on the same 2 023 sequences at five alignment widths, at one thread and at eight threads. The peak grows linearly with the number of alignment positions. The grey area is the part that does not depend on the width (974 MB at one thread, 922 MB at eight), which grows with the number of sequences. The blue area is the part that grows with the width (0.389 kB per sequence and per alignment position at one thread, 0.583 kB at eight). The areas cover only the measured range.

times faster. The most recent measurement, on the night of 12 to 13 October, ran both tools on the same machine, in 3 368 s and 263.8 s, which is 12.8 times. At four batches (135 s), the gain is 22 times compared with the median of SATIVA. The round with four pinned batches (130.8 s) gives 26 times compared with SATIVA the same night. The four-batch series were not all measured at the same time as SATIVA. A gain of 22 to 26 times is therefore an order of magnitude rather than a direct measurement.

The distribution of the subsets limits the speedup of the placement (25 subsets in 7/6/6/6, which is 3.57 at most at equal cost per subset). The measured 3.65 is within the spread of the three rounds with the same number of batches (1.3 to 3.5%). The same configuration, measured five days earlier on the same machine, was 9 to 22% faster. The speedup is therefore compared only within a given session.

With each batch pinned on a distinct node (`-nodelist`, checked in `sacct`), the placement takes 62.7 s (median of four rounds, from 57.7 s to 64.6 s), against 64.9 s on a single machine. The gap of 3% is smaller than the spread of the four rounds (12%). The memory bandwidth of a node therefore does not bound the placement, and the limit remains the distribution of the subsets. The reference step, which is not pinned, is slower by 11 s because of the node it was assigned to, which reduces the efficiency of the whole run in these experiments to 54%.

#### S3 Initial flags, mislabels found and collateral flags

Figure 1D of the main text sorts each flagged sequence into one of three classes. The reference is the result of SATIVA on the unmodified database (92 flags without confidence threshold, 52 at the 0.511 threshold). We subsequently mislabel sequences and run both tools. An *initial flag* is an unmodified sequence that the reference flags. A *mislabel* is a sequence whose label we changed. A *collateral flag* is an unmodified sequence that the reference does not flag, but that a tool flags once the sequences are mislabelled. For each sequence, we record which tool flags it.

The reference is the decision of SATIVA and not a ground truth, which we nevertheless use

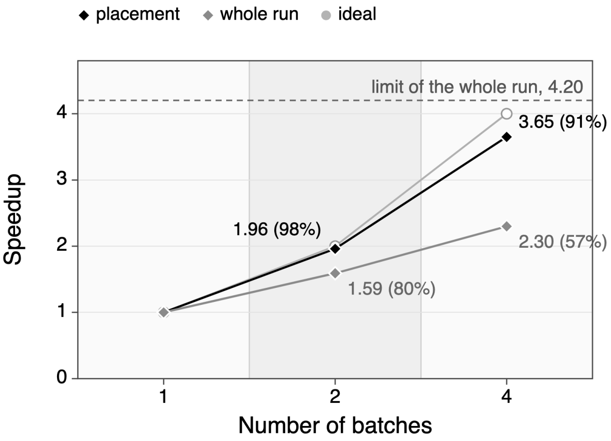


Figure S2: Speedup of the placement of the 7 051 sequences in one, two and four batches, median of three rounds each, all the batches of a round on the same machine. The speedup is the time at one batch divided by the time at $n$ batches, with the efficiency in brackets (speedup divided by $n$). The light grey line indicates the ideal speedup.

for both tools. For either tool, we cannot simply subtract the reference from the flags after mislabelling, because a mislabel changes the neighbourhood of the other sequences and so how they are judged, so that a sequence of the reference can lose its flag and another sequence can gain one.

Table S5 gives the per-dataset means, and Figure 1D of the main text gives the share of each group. At threshold 0.511 and 5%, both tools find 44 of the 50 initial flags, and each tool misses about four.

SATIVA-epang finds almost all the mislabels that SATIVA finds (36 in common, fewer than one specific to SATIVA) and identifies 11 additional ones. More than half of the mislabels (56 out of 104) escape both tools, because recall depends on the neighbours that already carry the mislabel (Section S6.2).

Collateral flags are caused by the mislabelling, since they are more numerous when more sequences are mislabelled (35 at 5% against 14 at 1%). The two tools agree on only about half of them (17 out of 35 at 5%), so each tool judges the neighbours of a mislabel differently. Without a threshold, collateral flags are nearly twice as numerous.

The distance of the mislabel affects recall up to the family, but recall subsequently levels off (Fig. S3). At 5% and a threshold of 0.511, SATIVA-epang finds half of the mislabels located at the family or above, and SATIVA 40%. At the species level, they find 28% and 24%, respectively. Collateral flags vary little with distance (from 20 to 29 per dataset) and also differ little between the tools.

The error bar of Figure 1D in the main text does not show this heterogeneity. Figure 1D uses the 90 datasets with 5% of mislabels (six ranks, five values of $m$ and three seeds). For each seed, the bar takes the mean over its 30 datasets, and it spans the three means, which differ by a few sequences at most. The datasets themselves differ considerably, by construction.

Collateral flags are found mostly next to the mislabels. For SATIVA-epang without a threshold, 4 623 of the 5 917 (78.1%) belong to a taxon touched by a mislabel, which means the taxon that received a sequence under its mislabel or the one that lost it, against 39.3% of the initial flags that remain flagged. This share is 95.4% when the mislabel is at the phylum level and 58.0% at the species level. This is consistent with a local disturbance of the judgement by the mislabel, although the two tools agree on only half of the collateral flags.

Table S5: Mean number of sequences per dataset, according to the tool that flags them after mislabelling, for the datasets with 1% (90 datasets) and 5% (90 datasets) mislabels. SATIVA is the reference for the initial flags.

| | | confidence $\geq 0.511$ | | no threshold | |
| --- | --- | --- | --- | --- | --- |
| class | flagged by | 1% | 5% | 1% | 5% |
| initial flags | both | 46.2 | 44.0 | 75.0 | 71.0 |
| | SATIVA only | 2.0 | 2.1 | 7.8 | 6.9 |
| | SATIVA-epang only | 1.9 | 2.0 | 2.9 | 3.6 |
| | neither | 1.4 | 2.1 | 5.5 | 7.4 |
| mislabels | both | 6.4 | 35.8 | 7.2 | 39.5 |
| (20.2 and 104.0) | SATIVA only | 0.1 | 0.8 | 0.2 | 1.1 |
| | SATIVA-epang only | 2.1 | 11.1 | 2.2 | 11.6 |
| | neither | 11.5 | 56.2 | 10.6 | 51.8 |
| collateral flags | both | 4.5 | 16.8 | 9.4 | 32.2 |
| | SATIVA only | 3.3 | 9.0 | 3.2 | 10.5 |
| | SATIVA-epang only | 6.4 | 9.0 | 13.6 | 18.2 |

#### S3.1 The confidence threshold and the OriginalLabelExclusion column

The OriginalLabelExclusion column does not allow any useful threshold. The column is saturated, because 99.0% of the 25 772 flags of SATIVA-epang over the 180 datasets have an exclusion greater than or equal to 0.99. No threshold on this column brings the flags on unmodified sequences below 19 809 out of 20 326, while a threshold on confidence goes down to 10 320. Confidence therefore filters effectively, whereas exclusion does not.

One confidence value, however, is remarkably frequent. 8 057 flags (31.3%) have a confidence of exactly 0.510, against 305 at 0.509 and 85 at 0.511, which is 26 to 95 times fewer. This value corresponds to the weighting coefficient of the parent branch when the declared taxon obtains no placement weight. The 8 057 all have an exclusion greater than or equal to 0.99.

The confidence threshold should therefore be set just above 0.51. A selection on held-out datasets finds the same value. We fitted it on the 60 datasets of one seed and evaluated it on the other 120. This procedure yields 0.511. On the held-out datasets, collateral flags drop from 3 960 to 1 656 ($-58\%$), at the cost of 4.0 points of recall. For a budget of 28 flags per dataset (30% of those without a threshold), confidence reaches this budget with a threshold, whereas no threshold on exclusion does.

In Figure 1D of the main text, the 0.511 threshold applies in the same way to the reference and to the flags after mislabelling. Computed on all datasets with 5% mislabels, without holding out any data and for description only, it removes 43% of the collateral flags (from 61 to 35 per dataset) and 9% of the mislabels found (from 52 to 48), for the sequences flagged by either tool.

### S4 Data and provenance

This section describes the database, the alignment, the computation and the tools. The repository (https://github.com/Aaramis/MislabelBench, `docs/data.md`) records each element and recomputes the digests and the counts at each run.

**Database.** GTDB r226 (Parks et al., 2022), file `ssu_all_r226.fna.gz`, downloaded on 2026-10-01 from https://data.gtdb.ecogenomic.org/releases/release226/226.0/genomic_files_all/ (sha256 digest in the repository), licence CC BY-SA 4.0. The repository records the selection rule, and the counts below are obtained by inspecting the file. The release has 1 053 664 sequences, 13 754 of them with a lineage starting with `d__Archaea`, and

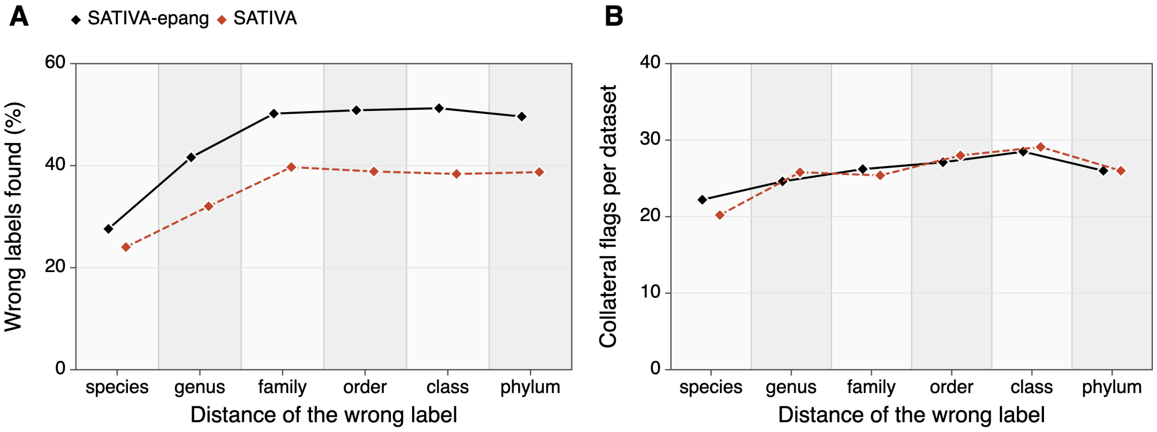


Figure S3: Mislabels found (A) and collateral flags (B) by distance of the mislabel, at 5% and threshold 0.511. Values are means per dataset over 15 datasets per distance.

7 051 of them at least 1 200 nucleotides long. These 7 051 sequences form the full set, used for the timing measurements with $S = 25$ subsets (Section S2). The benchmark set of 2 023 sequences is drawn from them by entire taxa with a fixed seed and is regenerated identically. The sequences are mislabelled in this set, and all the archaeal detection and correction results come from it.

Table S6: Candidate datasets. A sequence is evaluable at a given rank if at least one other sequence carries the same label at that rank. Otherwise, once pruned from the tree, it has no sequence of its own label to be placed back next to.

| candidate set | sequences | evaluable at genus | evaluable at species | from two genomes |
| --- | ---: | ---: | ---: | ---: |
| representatives (`ar53_ssu_reps`) | 4 448 | 78.4% | 0.0% | 0.0% |
| all sequences (`ssu_all`) | 13 754 | 95.7% | 81.5% | 69.4% |
| after the filter, used here | 7 051 | 91.7% | 72.7% | 64.1% |
| Lachnospirales, all sequences | 14 473 | 99.5% | 95.6% | 90.9% |
| Lachnospirales after the filter, used here | 6 929 | 99.2% | 96.2% | 88.5% |

The set of representatives holds one sequence per species, so that removing a sequence leaves nothing to place it against, and the set is therefore not suitable. The length filter removes 6 703 fragments (49% of the archaeal sequences) and reduces species-level evaluability by approximately nine points, because these fragments were most often the only sequence of their species.

**Alignment.** Rfam covariance model RF01959 (*SSU_rRNA_archaea*), Rfam 15.1 (Ontiveros-Palacios et al., 2025), extracted from `Rfam.cm.gz` with `cmfetch`. The extracted model is committed to the repository. This model is identical to the published RF01959 up to the padding of one field `DESC`, and its `CKSUM` is 2 012 181 519 in both files. The alignment uses `cmalign -matchonly` (Infernal 1.1.5 (Nawrocki and Eddy, 2013)), which keeps only the consensus positions; every alignment built from GTDB in this supplement comprises 1 478 alignment positions.

**Computation.** All run time experiments were executed on the cluster of the Institut Français de Bioinformatique.

**Tools.** Both tools come from bioconda (Grüning et al., 2018), pinned by version and by build string, namely `sativa-epang 0.10.2 (py314hab16a5f_0)` and `sativa 0.9.3 (py312h031d066_0)`. The SATIVA-epang recipe points to the archive of release `v0.10.2`, commit `e687646` of the tool repository; `sativa 0.9.3` matches commit `68284c2`, from which

SATIVA-epang derives. Neither tool was built by hand.

**Simulated reference.** RAxML Grove database (Höhler et al., 2022), 127 329 trees. The tree drawn is tree `71741`, with the GTR model and $\alpha = 0.571$. AliSim (Ly-Trong et al., 2022) is run with the scripts of the database, pinned by commit. For rank $r$ (from 1 to 7), the taxonomy splits the tree into $\mathrm{round}(400^{r/8})$ groups, at least 2 (Section S7.1).

### S5 The benchmark, its grid and its error types

The grid comprises 180 datasets, corresponding to six distances from species to phylum, two rates, five values of $m$ (1, 2, 3, 5 and 10), the number of sequences sharing the same mislabel, and three seeds. Each dataset is checked against the truth it declares before use, and each donor group keeps at least one correctly labelled member, since the mislabel would otherwise be undetectable by construction. This $m$ is unrelated to $S$, the number of subsets.

For each dataset, the donor taxa are drawn uniformly at random among those with at least one more member than the number $m$ of sequences per mislabel, so that each keeps a correctly labelled member. The $m$ sequences are drawn uniformly within the taxon, and the mislabel uniformly among the labels that differ at the chosen rank and share the rank above. Whole groups of $m$ sequences are added until the requested proportion is reached, so the proportion obtained can exceed it, for example 110 sequences instead of 101 with 5% and $m = 10$.

#### S5.1 The seven error types

SATIVA removes a sequence from the tree, places it back, and assesses where it is placed (Kozlov et al., 2016). If the sequence is placed far away from the sequences that carry the same name, SATIVA flags it. However, if other sequences carry the same mislabel, the sequence is placed next to them and the placement appears to be consistent with its label.

We mislabelled sequences in seven ways in order to assess whether SATIVA-epang behaves like SATIVA in each case (Fig. S4). The measure is recall, that is, the share of mislabels found. A recall of 0.9 means that nine out of ten mislabels are identified.

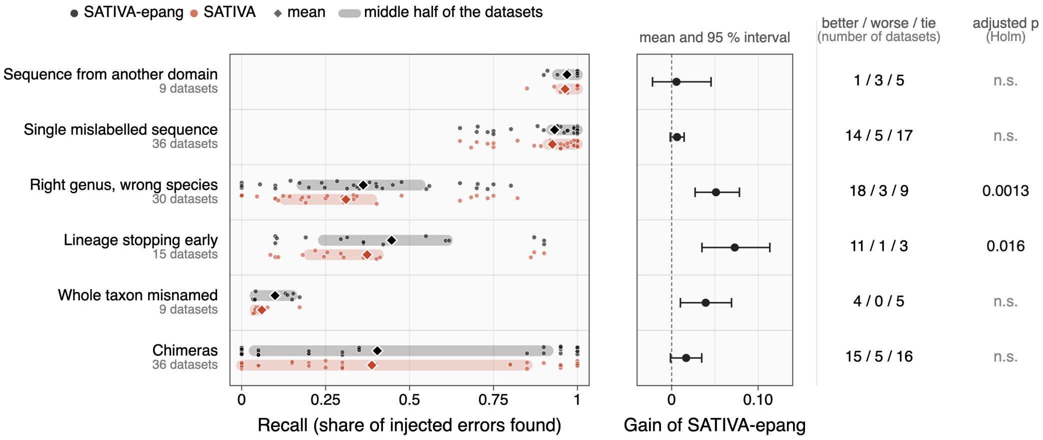


Figure S4: Recall of each tool at confidence threshold zero for six of the seven error types. Each dot represents a dataset, the light bar covers the middle half of the datasets, and the diamond indicates their mean. The right-hand plot shows the mean gain of SATIVA-epang over SATIVA with its 95% confidence interval, the dashed line marking no difference. The next two columns give the number of datasets where SATIVA-epang does better, worse or the same, and the $p$ of the paired Wilcoxon test after Holm correction, written n.s. above 0.05. The seventh type, several sequences sharing a mislabel, depends on $m$ and has its own figure (Fig. S6). The chimera has one too, according to the share of the named parent (Fig. S5).

**A single sequence.** A single sequence is mislabelled, while all its neighbours are correctly labelled. This is an isolated mislabel, such as a sample swap or a typing mistake. It is the easy case for which SATIVA was designed, and both tools find it in about nine out of ten cases.

**Several sequences sharing a mislabel.** These sequences sit next to each other in the tree, and each one confirms the label of the others. A mislabel is often copied to neighbouring sequences when annotating by similarity, which creates whole mislabelled subtrees. This is the case in which the two tools differ most (Section S6.2).

**Right genus, wrong species.** This mislabel typically results from a confusion between close species or from a name that has become obsolete. It is subtle, because the sequence stays close to its neighbours; it is found in about one case out of three. When it is found, both tools almost always point to the right level, here the species.

**A whole taxon misnamed.** A whole genus or family receives a wrong name. This imitates a taxonomic revision that was not carried over, where a group keeps its old name. When a sequence is removed, the remaining neighbours all carry the same mislabel and confirm it. Both tools almost always miss such mislabels (recall 0.097 for SATIVA-epang and 0.062 for SATIVA over 54 taxa and 226 sequences). Recall is lower for groups whose members are almost identical (0.012) than for scattered groups (0.339).

**A lineage stopping early.** Real databases already contain many sequences known only down to the genus or family level, so without a species name, and sometimes even without a genus. We truncated the labels of half of the sequences that are not mislabelled to mimic this situation, on fifteen datasets with 5% mislabels. Both tools accept these incomplete labels, except a completely empty label, which makes the parsing of the taxonomy fail. Recall decreases for both tools, from 0.531 to 0.440 for SATIVA-epang and from 0.420 to 0.368 for SATIVA, and SATIVA-epang keeps its lead (Fig. S4).

**A sequence from another domain.** Bacterial sequences are given the label of an archaeon, which imitates a contamination, for example bacterial DNA in an archaeal genome. These sequences are substantially different from the archaeal ones, and both tools flag at least 93% of them. A simple filter on the alignment quality would also identify them, without a tree, because they align less well (median of 1 009 bits against 1 509 for the archaea). However, this does not drive the detection, because among them the flagged sequences and the others align equally badly. A foreign sequence that is alone in its species is flagged every time (299 out of 299). If another foreign sequence shares its mislabel, it is flagged 74 times out of 94. This again reflects the effect of a second sequence with the same mislabel. We also measured the alignment difficulty before and after adding these sequences, with AlDiScore (Bodynek et al., 2026), which predicts a difficulty from 0 to 1 from the unaligned sequences (commit `cc2de71f`). The difficulty is 0.101 for the archaea alone and changes only marginally when the foreign sequences are added.

**A chimera.** We simulate chimeric sequences, not chimeric annotations. Each one is an aligned 16S rRNA sequence built from two real sequences, the beginning of one and the end of the other. Such sequences form in barcoding, when an unfinished fragment acts as a primer on another sequence during PCR amplification. Chimeras occur in 16S rRNA databases, where they can pass for a new species (Haas et al., 2011). Our chimera carries the label of the parent that provides the beginning. Such a chimera is flagged only if the other parent provides the larger share. If the named parent provides only the first quarter, 90 to 98% of the chimeras are flagged. At half, it is 15 to 33%, and at three quarters almost none (Fig. S5). The taxonomic distance between the two parents, which we varied from genus to phylum, has little effect. The two tools do not differ in a detectable way (Fig. S4), nor when they are compared separately at each of the four ranks, where the mean difference in recall ranges from +0.006 to +0.022 over nine datasets each.

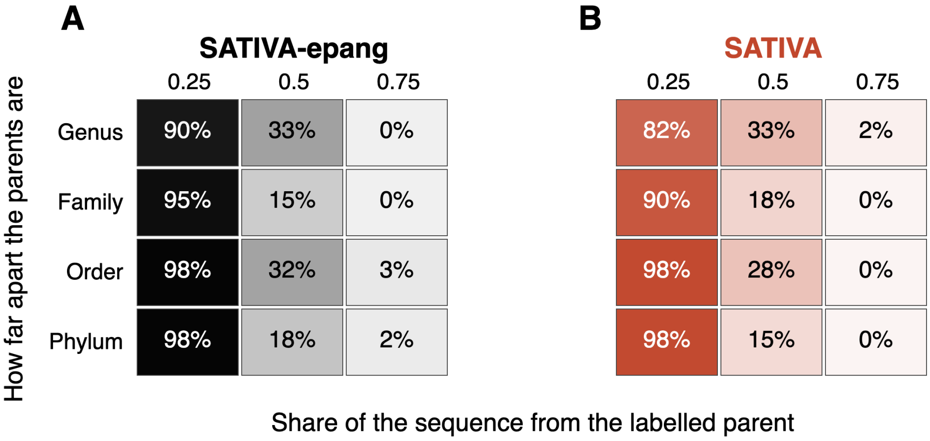


Figure S5: Share of chimeras flagged at threshold zero, out of 60 per combination of distance and cut point (three datasets of twenty), by the share of the sequence provided by the labelled parent (cut point) and the taxonomic distance between the two parents. We crossed four distances (genus, family, order and phylum), three cut points and three seeds, with twenty chimeras per dataset, which yields 36 datasets of 2 043 sequences. At cut points 0.25 and 0.50, the proposed lineage is that of the other parent in 95 to 100% of the flags.

**Statistical comparison of the two tools.** The two tools are run on the same datasets, and the comparison is therefore paired. The unit is the dataset, with one recall per dataset and per tool. For each error type, Fig. S4 gives the mean difference in recall (SATIVA-epang minus SATIVA) with its 95% confidence interval, then the number of datasets where each tool performs better. To get the interval, we redraw the datasets at random 10 000 times, so that a dataset can appear twice or not at all, and recompute the mean difference each time. The interval contains the central 95% of these means. The test is an exact Wilcoxon signed-rank test, which handles zero differences and tied ranks exactly. The $p$ values are corrected by Holm's method over the sixteen comparisons of this supplement (Fig. S4, the four parent distances of the chimeras and Fig. S6). The datasets of one grid share the same starting database and are not independent. The $p$ values are therefore indicative only, and the interval on the difference is more informative.

SATIVA-epang performs markedly better when the genus is correct and the species incorrect (+0.051), and when the lineage stops early (+0.073). For an entire misnamed taxon, the difference is positive (+0.039), but on nine datasets with five tied, the test is not conclusive. For a single sequence, a sequence from another domain and the chimeras, no difference is detectable. This does not necessarily prove that the two tools are equivalent, but only that these datasets do not allow us to distinguish among them.

**What these types have in common.** In every case, what matters is the number of neighbours that already carry the mislabel. If none is left, the error is usually detected, whereas if many are left, it usually goes undetected. An entire misnamed taxon is the extreme case. For foreign sequences, the only difference is whether a neighbour with the same mislabel exists or not. For the chimera, the share of the other parent plays the role of that neighbour. On the simulated reference (Höhler et al., 2022; Ly-Trong et al., 2022), recall also decreases when the number of sequences per mislabel increases. This is a limit of the approach, which relies on the neighbours of a sequence, and not a property of either tool.

### S6 Mislabels found

#### S6.1 Comparing the two tools, dataset by dataset

Fig. S6 shows the mean recall of each tool for each value of $m$, the number of sequences sharing the same mislabel, together with the difference between the two tools and its test. Over the entire grid, SATIVA-epang finds more mislabels on 119 datasets, SATIVA on 8, and the two tools tie on 53. The mean difference is $+0.101$ (95% confidence interval from $+0.084$ to $+0.120$) and the exact Wilcoxon test, after correction, gives $p < 10^{-26}$. The difference is small at both ends of the range, for opposite reasons. At $m = 1$, both tools find nearly all mislabels (recall about 0.93), so there is almost nothing left to gain ($+0.006$). At $m = 10$, both find very few (about 0.09), so the gain is again close to zero ($+0.005$).

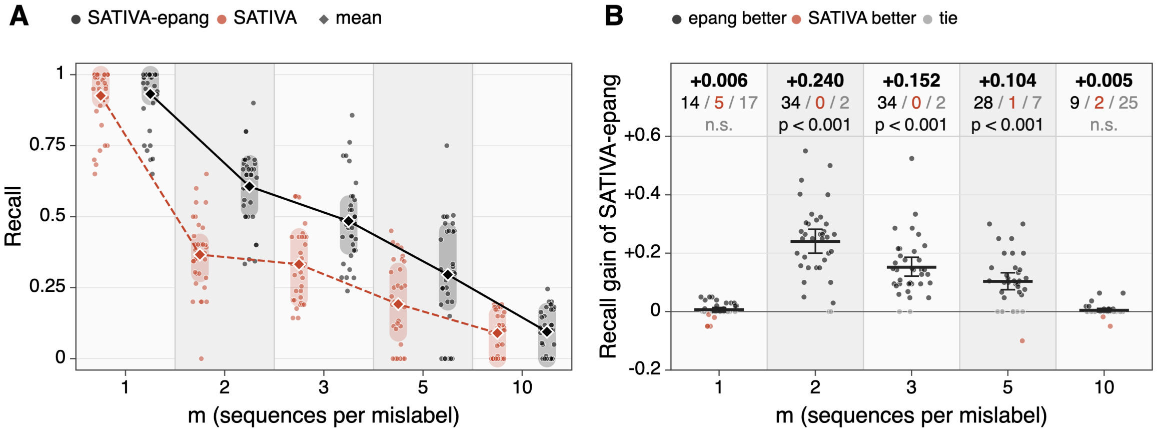


Figure S6: **(A)** Recall at confidence threshold zero by the number $m$ of sequences that share the same mislabel ($m = 1, 2, 3, 5$ or $10$). Each dot represents a dataset (36 per value of $m$), the light bar covers the middle half of the datasets, and the diamond indicates their mean. **(B)** Difference in recall between SATIVA-epang and SATIVA on the same dataset, black when SATIVA-epang finds more, red when SATIVA finds more and grey for a tie. The thick line is the mean, also indicated at the top, and the thin bar is its 95% confidence interval, obtained by redrawing the datasets at random 10 000 times and recomputing the mean each time. Above, the number of datasets where SATIVA-epang does better, worse or the same (same colours), then the $p$ of the exact paired Wilcoxon test after Holm correction, written n.s. above 0.05.

Of the 11 178 mislabels, SATIVA-epang finds 48.7% and SATIVA 38.6%. Together, the two tools find 4 203, and neither of them finds 5 617, which is half. Where the two tools contradict each other on a sequence, SATIVA-epang is right alone 1 243 times and SATIVA 115 times. The gap between the two tools is therefore real, but it is smaller than the gap between each of them and the truth.

#### S6.2 What drives detection

Recall does not only depend on the number of subsets $S$ but on the share of a sequence's surviving neighbours that carry the mislabel (Table S7).

Table S7: Recall by band of the share of surviving neighbours that carry the mislabel.

| share | 0 to 0.2 | 0.2 to 0.4 | 0.4 to 0.6 | 0.6 to 0.8 | 0.8 to 1.0 |
| --- | --- | --- | --- | --- | --- |
| recall | 0.867 | 0.600 | 0.327 | 0.110 | 0.011 |

##### S6.3 The gain does not come from a lower threshold

Over the 180 datasets and without a confidence threshold, SATIVA-epang flags more sequences than SATIVA, with 25 772 flags against 23 758, which is 8.5% more, but it also finds 26.1% more mislabels. Its extra flags are therefore more often true mislabels than the flags both tools raise (26.5% against 19.9%, Table S8). A tool that gained recall by lowering a threshold would show the opposite profile, because the flags only it raises would be less often true mislabels than the shared ones. The flags raised by SATIVA-epang alone are true mislabels in 26.5% of cases, against 4.3% for those raised by SATIVA alone, which is six times more.

Table S8: Share of flags that fall on a mislabelled sequence, according to the tool that raises them.

| raised by | flags | of which mislabels | share |
| --- | ---: | ---: | ---: |
| both tools | 21 086 | 4 203 | 19.9% |
| SATIVA-epang only | 4 686 | 1 243 | **26.5%** |
| SATIVA only | 2 672 | 115 | **4.3%** |

##### S6.4 Finding and correcting

A mislabel found is not always a mislabel corrected. We call a mislabel corrected when the lineage the tool proposes agrees with the true one down to the rank that was changed, which is the correction a user would apply. When 5% of sequences are mislabelled and with the 0.511 threshold, both tools propose the right label for about 95% of the mislabels they find (Table S9). The gain of SATIVA-epang therefore carries over to the correction, with 45.0 mislabels corrected per dataset against 34.8, which is 29% more. Without a threshold, SATIVA-epang corrects more in 112 datasets, fewer in 14 and as many in 54, against 119, 8 and 53 for detection. If the entire lineage must be exact, down to the species, the share of all mislabels that are corrected drops from 43.9% to 34.8% for SATIVA-epang and from 34.0% to 25.2% for SATIVA, because the proposed lineage often differs from the true one below the changed rank.

Table S9: Mislabels found and corrected per dataset, with 5% of sequences being mislabelled (90 datasets with approximately 104 mislabels each). The last column indicates the share of all the mislabels for which the entire proposed lineage is exact.

| threshold | tool | found | corrected | corrected among found | exact lineage |
| --- | --- | ---: | ---: | ---: | ---: |
| none | SATIVA | 40.6 | 37.7 | 93.0% | 27.3% |
| none | SATIVA-epang | 51.1 | 47.4 | 92.8% | 36.6% |
| 0.511 | SATIVA | 36.7 | 34.8 | 95.0% | 25.2% |
| 0.511 | SATIVA-epang | 47.0 | 45.0 | 95.8% | 34.8% |

### S7 Two controls

#### S7.1 A simulated reference

This control starts from a reference whose labels are correct by construction. The tree and the evolutionary model come from RAxML Grove (Höhler et al., 2022), a database that held 127 329 trees at the date of our download (9 October 2026). Eleven meet our criteria (DNA, a single partition, 400 to 2 100 taxa, 1 200 to 1 800 sites, and a GTR model with gamma-distributed rates across sites, whose exchange rates, base frequencies and gamma shape parameter are all given), and a fixed seed draws one of them, tree `71741`, with 400 taxa and 1 778 sites. AliSim (Ly-Trong et al., 2022) simulates the sequences along this tree under these parameters (GTR+G, $\alpha = 0.571$). The details of provenance are provided in Section S4.

The tree contains no taxonomy, and we therefore derive one from its shape. For each of the seven ranks, numbered from 1 (the broadest) to 7 (the narrowest), we cut the tree into nested groups, opening the shallowest branchings first until a target number is reached. For rank $r$, this number is the number of sequences to the power $r/8$, rounded, which gives from 2 groups at rank 1 to 189 at rank 7 for 400 sequences. Each rank therefore refines the one above by the same factor, and no number is chosen by hand. Each group descends from a single ancestor, which we check before any sequence is mislabelled. On this tree, 61.3% of the sequences have another sequence in their group at rank 7 and 84.2% at rank 6. The remaining sequences are alone in their group and cannot be used to test that rank.

Without mislabels, SATIVA-epang flags 4 out of 400 sequences and SATIVA flags 3. Two are shared by the two tools. These two sequences are alone in their group at the highest rank and have no neighbour to place them back, so we do not count them. The others, two for SATIVA-epang and one for SATIVA, have a confidence of exactly 0.510, the value described in Section S3.1. This yields two false positives out of 398 sequences for SATIVA-epang and one out of 398 for SATIVA without a threshold, and none with the threshold of 0.511.

To test whether other sequences take over these flags, we remove the four flagged sequences and run both tools again on the 396 remaining ones. Neither tool flags any sequence, and a control run on the 400 sequences reproduces the four flags. The flags therefore stay with these sequences and do not move to others.

The mislabels are added with the same program as on the real database (Section S5), so the draw follows the same rules. 5% of the sequences are mislabelled, the mislabel is the label of another group at rank 5, 6 or 7 (called family, genus and species by analogy with a real taxonomy), 1, 2, 3 or 5 sequences ($m$) share each mislabel, and three seeds give 36 datasets.

With mislabels, both tools behave as on the real grid (Fig. S7). Averaged over the 36 datasets, recall is 0.56 for SATIVA-epang against 0.50 for SATIVA at threshold 0.511, and 0.65 against 0.60 without a threshold. SATIVA-epang is better on 6 of the 9 datasets at $m = 2$ (sign test, $p = 0.031$) and on 5 at $m = 3$. The two tools tie everywhere at $m = 1$ and $m = 5$.

One limitation is that the simulation produces no gaps, so that the alignment is correct by construction. This dataset serves as a control and does not add any result.

#### S7.2 Replication on a bacterial order

To verify that the results do not depend on archaea-specific data properties, we repeat the test on a group of bacteria. We choose the order Lachnospirales. Among all the classes and orders of the release, it is the closest to the archaeal dataset in the number of sequences after filtering and in the share of sequences evaluable at the species level. The alignment uses the bacterial model RF00177.

On the unmodified database (6 929 sequences), SATIVA-epang flags 352 sequences and SATIVA 443, with 314 being shared between the two tools, which is an agreement (Jaccard) of 0.65 against 0.67 for the archaea. SATIVA-epang takes 523 s and SATIVA 5 120 s, which is 9.8

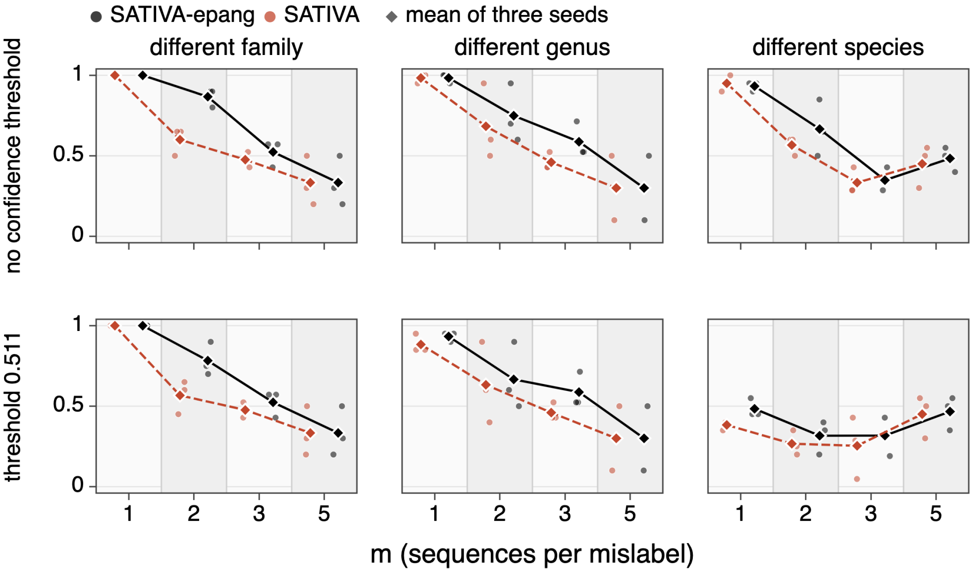


Figure S7: Recall of each tool on the simulated reference, with 5% mislabels, by the number $m$ of sequences that share the same mislabel. The columns give the distance of the mislabel (a different group at rank 5, 6 or 7, labelled family, genus and species by analogy with a real taxonomy), the rows the confidence threshold (none, then the recommended 0.511). Each dot represents a seed (three per panel), and the diamond indicates their mean.

times longer, against 11.4 times for the archaea. The bacterial figure comes from a single run, the archaeal figure from a median of four. On the subset of 2 008 sequences, the tools flag 76 and 82 sequences, with 72 being shared (agreement of 0.84 against 0.80 for the archaea), in 65 s against 620 s. The alignment difficulty of this subset (AlDiScore) is 0.044, against 0.101 for the archaea (a bacterial order against a whole archaeal domain).

We subsequently repeat the procedure on fifteen datasets with mislabels at family distance and 5% (five values of $m$, three seeds), drawn from this subset. SATIVA-epang performs better at $m = 2$ and 3, by $+0.32$ and $+0.21$ against $+0.24$ and $+0.15$ for the archaea (Fig. S8). At $m = 1$ and 10 the difference is small ($+0.003$ and $+0.023$, against $+0.006$ and $+0.005$ for the archaea). At $m = 5$ the gain disappears for the bacteria ($+0.007$ against $+0.10$). With three seeds per $m$, the sign test cannot go below 0.25, even when SATIVA-epang wins on all three, so we give no $p$ value for the bacteria. The replication therefore confirms the gain at $m = 2$ and 3, but not at $m = 5$.

#### S8 Agreement with SATIVA on the unmodified database

This section compares the flags of the two tools on the unmodified databases, before any sequence is mislabelled and without any confidence threshold (Table S10). The first row is the benchmark set, which we mislabel afterwards. The second is the full set, used for the timing experiments. Among the 82 shared flags of the benchmark set, 78 have the same rank, 74 the same proposed label and 70 the same full taxonomic path.

#### S9 Replaying the benchmark

The repository (https://github.com/Aaramis/MislabelBench, `docs/reproduce.md`) gives the commands to replay the benchmark. The commands generate the 180 datasets from their seeds, run both tools on each one, and subsequently rebuild every table.

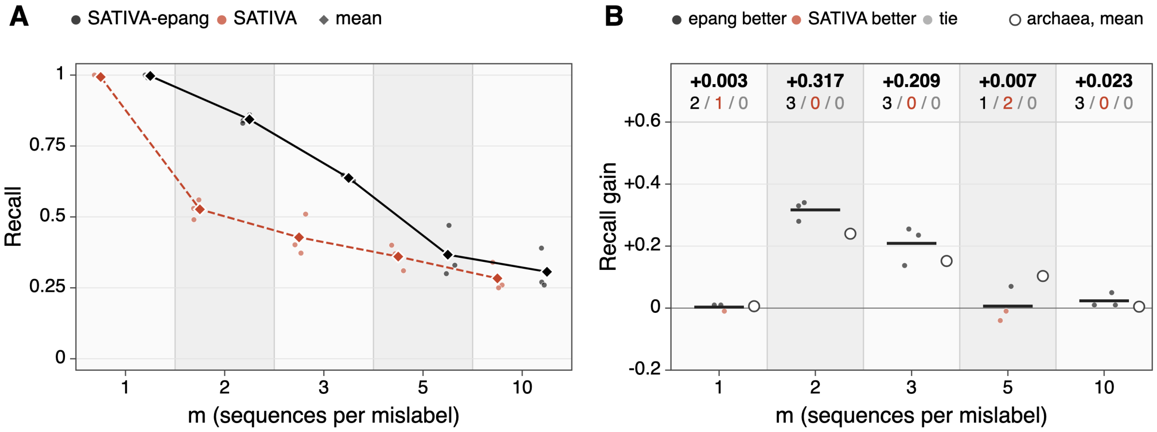


Figure S8: Recall on the bacterial order, without confidence threshold, with 5% mislabels at family distance. A, recall of each tool by the number $m$ of sequences that share the same mislabel ($m = 1$, 2, 3, 5 or 10). B, gain of SATIVA-epang over SATIVA. Each dot represents a seed (three per $m$), and the diamond and the black line indicate their mean. Above B, the mean and the number of seeds where SATIVA-epang performs better, worse or the same. The empty circle represents the mean gain for the archaea.

Table S10: Flags shared by the two tools and flags specific to each tool on the unmodified database, for the benchmark set (2 023 sequences) and the full set (7 051). The Jaccard index is the number of shared flags divided by the number of flags of either tool.

| | SATIVA | SATIVA-epang | shared | SATIVA only | SATIVA-epang only | Jaccard |
|---|---:|---:|---:|---:|---:|---:|
| Benchmark set | 92 | 93 | 82 | 10 | 11 | 0.796 |
| Full set | 401 | 469 | 350 | 51 | 119 | 0.673 |

The benchmark is a Nextflow workflow (Di Tommaso et al., 2017) where each process runs in its own container, because the two tools pin incompatible Python versions. Nothing needs to be installed except Nextflow and a container engine. Each run leaves a record of the files it read, the processor model, and whether the node was reserved for it. No figure uses a time measured on a shared node, and the repository verifies this (`bin/verify`).

Brian J. Haas, Dirk Gevers, Ashlee M. Earl, Mike Feldgarden, Doyle V. Ward, Georgia Giannoukos, Dawn Ciulla, Diana Tabbaa, Sarah K. Highlander, Erica Sodergren, Barbara

Methé, Todd Z. DeSantis, The Human Microbiome Consortium, Joseph F. Petrosino, Rob Knight, and Bruce W. Birren. Chimeric 16S rRNA sequence formation and detection in Sanger and 454-pyrosequenced PCR amplicons. *Genome Research*, 21(3):494–504, 2011. doi: 10.1101/gr.112730.110.

Dimitri Höhler, Wayne Pfeiffer, Vassilios Ioannidis, Heinz Stockinger, and Alexandros Stamatakis. RAxML Grove: an empirical phylogenetic tree database. *Bioinformatics*, 38(6):1741–1742, 2022. doi: 10.1093/bioinformatics/btab863.

Alexey M. Kozlov, Jiajie Zhang, Pelin Yilmaz, Frank Oliver Glöckner, and Alexandros Stamatakis. Phylogeny-aware identification and correction of taxonomically mislabeled sequences. *Nucleic Acids Research*, 44(11):5022–5033, 2016. doi: 10.1093/nar/gkw396.

Nhan Ly-Trong, Suha Naser-Khdour, Robert Lanfear, and Bui Quang Minh. AliSim: a fast and versatile phylogenetic sequence simulator for the genomic era. *Molecular Biology and Evolution*, 39(5):msac092, 2022. doi: 10.1093/molbev/msac092.

Eric P. Nawrocki and Sean R. Eddy. Infernal 1.1: 100-fold faster RNA homology searches. *Bioinformatics*, 29(22):2933–2935, 2013. doi: 10.1093/bioinformatics/btt509.

Nancy Ontiveros-Palacios, Emma Cooke, Eric P. Nawrocki, et al. Rfam 15: RNA families database in 2025. *Nucleic Acids Research*, 53(D1):D258–D267, 2025. doi: 10.1093/nar/gkae1023.

Donovan H. Parks, Maria Chuvochina, Christian Rinke, Aaron J. Mussig, Pierre-Alain Chaumeil, and Philip Hugenholtz. GTDB: an ongoing census of bacterial and archaeal diversity through a phylogenetically consistent, rank normalized and complete genome-based taxonomy. *Nucleic Acids Research*, 50(D1):D785–D794, 2022. doi: 10.1093/nar/gkab776.
